# Prolonged Exposure to Extracellular Polyphosphate Alters Myosin II Localization, Lysosomal Activity, and mRNA Stability in *Dictyostelium discoideum*

**DOI:** 10.64898/2026.12.07.771897

**Authors:** Simon K. Shrestha, Anushka Tennakoon, Abdelrahman A.H. Khader, Richard H. Gomer, Ramesh Rijal

## Abstract

Inorganic polyphosphate (polyP) secreted by some bacterial pathogens and produced endogenously as an extracellular signal by *Dictyostelium discoideum* inhibits phagosome acidification and reduces the killing of ingested bacteria, but the downstream mechanisms are poorly understood. At ∼200 µg/mL, polyP also causes chemorepulsion of *D. discoideum* cells, and we previously examined how this affects the proteome and phosphoproteome of cells. At 15 µg/mL, polyP inhibits *D. discoideum* phagosome acidification and bacterial killing without inducing chemorepulsion. To elucidate how *D. discoideum* responds to 15 µg/mL polyP, we performed proteomics and phosphoproteomics. Out of 4,064 quantified proteins, polyP increased levels of 87 proteins and decreased levels of 101 proteins. Of 359 phosphoproteins quantified, 11 showed increased and four showed decreased phosphopeptide abundance. Many of the polyP-regulated proteins are associated with ribosome processing, kinase signaling, and mRNA surveillance. PolyP also affected phosphorylation of signal transduction, cytoskeleton, translation, and RNA-associated proteins. In polyP-treated cells, decreased levels of V-ATPase catalytic subunit A were accompanied by reduced lysosomal β-hexosaminidase activity, and increased abundance of a myosin II heavy-chain phosphopeptide was accompanied by redistribution of myosin II from the cell cortex to the cytoplasm. After transcription was inhibited, *DDB_G0281067* and *gpdA* mRNA levels fell in untreated cells. More of each transcript remained on average in polyP-treated cells at 120 minutes, but a difference between treatments was not demonstrated. Together, this work supports the idea that extracellular polyP may reprogram host cellular pathways regulating cytoskeletal organization, lysosomal activity, and mRNA turnover to reduce the killing of ingested bacteria.

**Importance:** The soil amoeba *Dictyostelium discoideum* feeds on bacteria by engulfing and digesting them, much as human immune cells called macrophages engulf and kill bacteria. However, some bacteria, including *Mycobacterium tuberculosis*, can survive after they are engulfed. We previously found that extracellular polyphosphate (polyP), a signal released by both amoebae and bacteria, helps ingested bacteria survive by interfering with the cell’s ability to kill them. Here, we show that prolonged exposure to polyP changes where myosin II, a protein involved in cell movement, is found in the amoeba and reduces the activity of a digestive enzyme. These findings identify changes in the host cell that may help explain how bacteria survive after they are engulfed by macrophages.

## Introduction

Inorganic polyphosphate (polyP) is a polymer of orthophosphates linked by high-energy phosphoanhydride bonds (1, 2). PolyP is a conserved molecule found from bacteria to mammals, functions as a primordial chaperone, and mediates adaptation to stress, nutrients, and energy metabolism (3–5). Bacterial polyP consists of long-chain (n ≥ 200) orthophosphate units and is critical for pathogenicity, virulence, and antibiotic resistance (6–9). During pathogenesis, bacteria accumulate and release polyP into the extracellular environment, and the extracellular polyP facilitates immune evasion and modulates host signaling pathways (10–13). Eukaryotic host cells also secrete extracellular polyP. In humans, platelet and mast cell dense granules contain short-chain polyP (∼60–100 phosphate units) that when released from cells promotes coagulation and inflammatory signaling (14–16).

The unicellular eukaryote *D. discoideum* lives on soil surfaces and eats bacteria. The cells secrete polyP, and when cells have overgrown their food source and are about to starve, the concomitant high levels of extracellular polyP (∼700 µg/mL) inhibit cytokinesis to cause cells to have high levels of stored nutrients (17). Extracellular polyP at ∼200 µg/mL also functions as a chemorepellent to disperse cells at the edge of a colony (18, 19). *D. discoideum* coordinates these responses to polyP by altering its proteome and phosphoproteome (19).

Macrophages fight bacterial infections by phagocytosis (20). *D. discoideum* feeds on bacteria by phagocytosis, and many *D. discoideum* proteins involved in phagocytosis are conserved in human neutrophils and macrophages (21–23). During phagocytosis, a bacterium is engulfed into a phagosome, which then acidifies and fuses with a lysosome to form a phagolysosome to kill and digest the ingested bacterium (24–26). Pathogens such as *Mycobacterium tuberculosis* prevent their killing in human macrophages by inhibiting phagosome acidification and lysosome activity (27).

*M. tuberculosis* accumulates extracellular polyP in a cell density dependent manner, and this extracellular polyP appears to potentiate the survival of *M. tuberculosis* ingested by phagocytes (13, 28)*. M. tuberculosis* lacking the polyphosphate kinase (*ppk*) gene survives poorly (29).

Treatment of human macrophage and *M. tuberculosis* co-cultures with the polyP-degrading enzyme exopolyphosphatase (PPX) increases killing of ingested bacteria (13). Conversely, adding exogenous polyP to co-cultures of macrophages and non-pathogenic *E. coli* promotes survival of the ingested bacteria (13). In *D. discoideum*, low levels of extracellular polyP (15 µg/mL) inhibit killing of ingested bacteria, and this effect requires the putative G protein-coupled polyP receptor GrlD (30), the arrestin-like protein AdcB, inositol hexakisphosphate kinase A (I6kA), the Rho GTPase RacE, and the target of rapamycin (TOR) component Lst8 (31). Similarly, purinergic receptors, mTOR, and I6kA appear to mediate the ability of polyP to inhibit killing of ingested bacteria in human macrophages (32). Pharmacologically inhibiting these host signaling pathways in human macrophages partially reverses polyP-mediated inhibition of phagosome acidification and potentiates killing of intracellular bacterial pathogens including *M. tuberculosis*, *Legionella pneumophila*, and *Listeria monocytogenes* (32).

Together, this suggests the intriguing possibility that there is a signal transduction pathway whereby either extracellular polyP, or polyP secreted by ingested bacteria, enables bacteria to survive in a phagosome. In this report, we used global proteomic and phosphoproteomic profiling of *D. discoideum*, followed by pathway and motif analyses, to elucidate these signal transduction pathways and identify the affected biological processes and phosphorylation motifs. Using targeted functional assays to verify these omics predictions, we find that extracellular polyP alters the cellular proteome and phosphoproteome, and that these alterations possibly regulate cytoskeletal rearrangements, lysosomal enzyme activity, and mRNA stability.

## Results

### Global proteomic and phosphoproteomic profiling identifies polyP-associated changes in *D. discoideum*

Extracellular polyP at 15 µg/mL inhibits the killing of ingested bacteria and thereby potentiates bacterial survival in *D. discoideum* without significantly affecting cell proliferation or inducing chemorepulsion (13, 18). To elucidate this effect, parental Ax2 cells were incubated with or without 15 µg/mL polyP for 24 hours, and lysates from three biological replicates were analyzed by proteomics and phosphoproteomics. Of 4,064 proteins quantified in the proteomic analysis (**Supplementary File S1, Tab 3**), polyP increased the abundance of 87 proteins and decreased the abundance of 101 proteins (**Figure 1A; Supplementary File S1, Tabs 4 & 5**). Proteins meeting nominal *p* < 0.05 are reported as exploratory observations. Proteins with missing values in one or more replicates or identified by only one representative peptide were excluded from the analysis and are listed separately in **Supplementary File S1 (Tabs 6 - 8)**.

**Figure 1.**
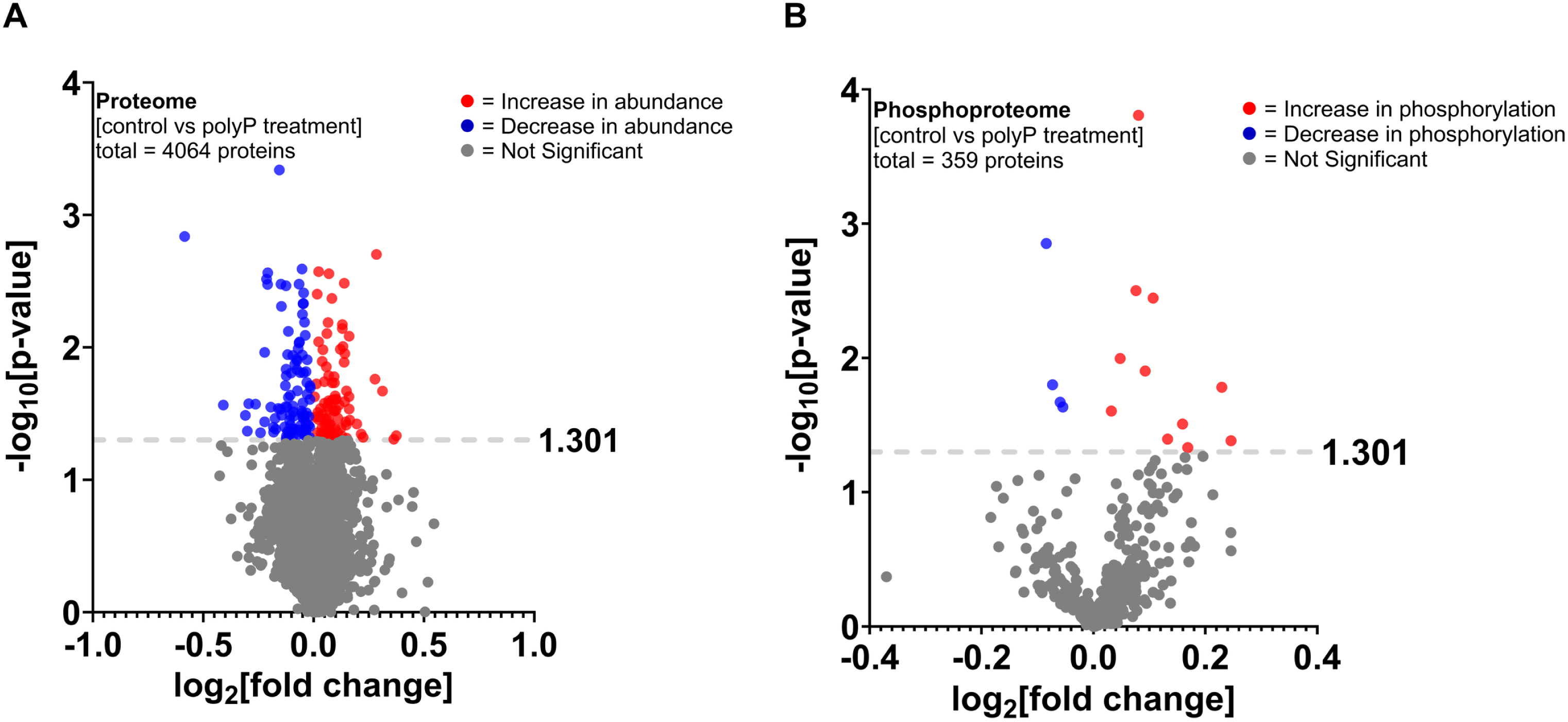
Comparative analysis of proteomic and phosphoproteomic changes induced by polyphosphate. (A, B) Volcano plots of protein and phosphoprotein abundance changes in wild-type *Dictyostelium* cells after 24 hours of treatment with or without 15 µg/mL polyphosphate (polyP) (*n* = 3 biological replicates). (A) Proteomic changes following polyP stimulation at 24 hours (n = 4064 proteins). (B) Phosphoproteomic changes following polyP stimulation at 24 hours (n = 359 phosphoproteins). The horizontal gray dashed line marks the statistical significance cutoff (*p* < 0.05, equivalent to −log_10_ [*p*-value] > 1.301). Red symbols indicate proteins or phosphoproteins with increased protein or phosphopeptide abundance; blue symbols indicate proteins or phosphoproteins with decreased protein or phosphopeptide abundance; gray symbols indicate non-significant proteins or phosphoproteins (A-B).

Phosphoproteomic analysis of the same samples quantified 359 phosphoproteins (**Supplementary File S2, Tab 3**). PolyP increased the phosphorylation of 11 proteins and decreased the phosphorylation of 4 proteins (**Figure 1B; Supplementary File S2, Tabs 4 & 5**). Because phosphopeptide enrichment detected low-abundance proteins absent from the unenriched proteome dataset, we normalized phosphoprotein intensities to total proteome abundance within each replicate. These measurements reflect net phosphopeptide abundance. Phosphoproteins meeting nominal *p* < 0.05 are reported as exploratory observations. Phosphoproteins with missing values in one or more replicates or identified by only one representative peptide were excluded from the analysis and are listed separately in **Supplementary File S2** (**Tabs 6 & 7**).

Methionine oxidation of the same samples quantified 1406 hits (**Figure S1; Supplementary File S3, Tab 3**). There were 72 oxidized peptide hits (70 proteins) with polyP-associated significant changes in methionine oxidation (**Figure S1; Supplementary File S3, Tabs 4 and 5**). Entries with missing values in one or more replicates were excluded from the analysis and are listed separately in Supplementary File S3 (**Tab 6**). Because methionine oxidation can occur during LC-MS/MS sample processing, these overlaps are exploratory (33). Across these datasets, one protein showed concurrent changes in protein and phosphopeptide abundance, two proteins showed concurrent changes in abundance and methionine oxidation, and one protein showed concurrent change in phosphorylation and methionine oxidation. The exosome-complex component RRP45 (Q55BJ2) showed decreased abundance and phosphorylation. V-type proton ATPase catalytic subunit A (P54647) and serine hydroxymethyltransferase (Q54Z26) showed decreased abundance and increased methionine oxidation, while myosin II heavy chain (P08799) showed increased phosphorylation and decreased methionine oxidation.

### Pathway and motif analyses identify polyP-associated changes in translation, cytoskeletal regulation, and RNA turnover

To identify cellular pathways associated with the polyP response, we performed functional-enrichment analysis. Accession numbers for both characterized and uncharacterized proteins were submitted to ShinyGO v0.85, and enrichment was evaluated using the *D. discoideum* STRING database (**Supplementary Files S4 and S5**). Analysis of the proteomic dataset identified enriched terms associated with translation and protein targeting, including formation of the free 40S ribosomal subunit, GTP hydrolysis and joining of the 60S ribosomal subunit, and signal recognition particle-dependent cotranslational protein targeting to the membrane (Figure 2A;

**Figure 2.**
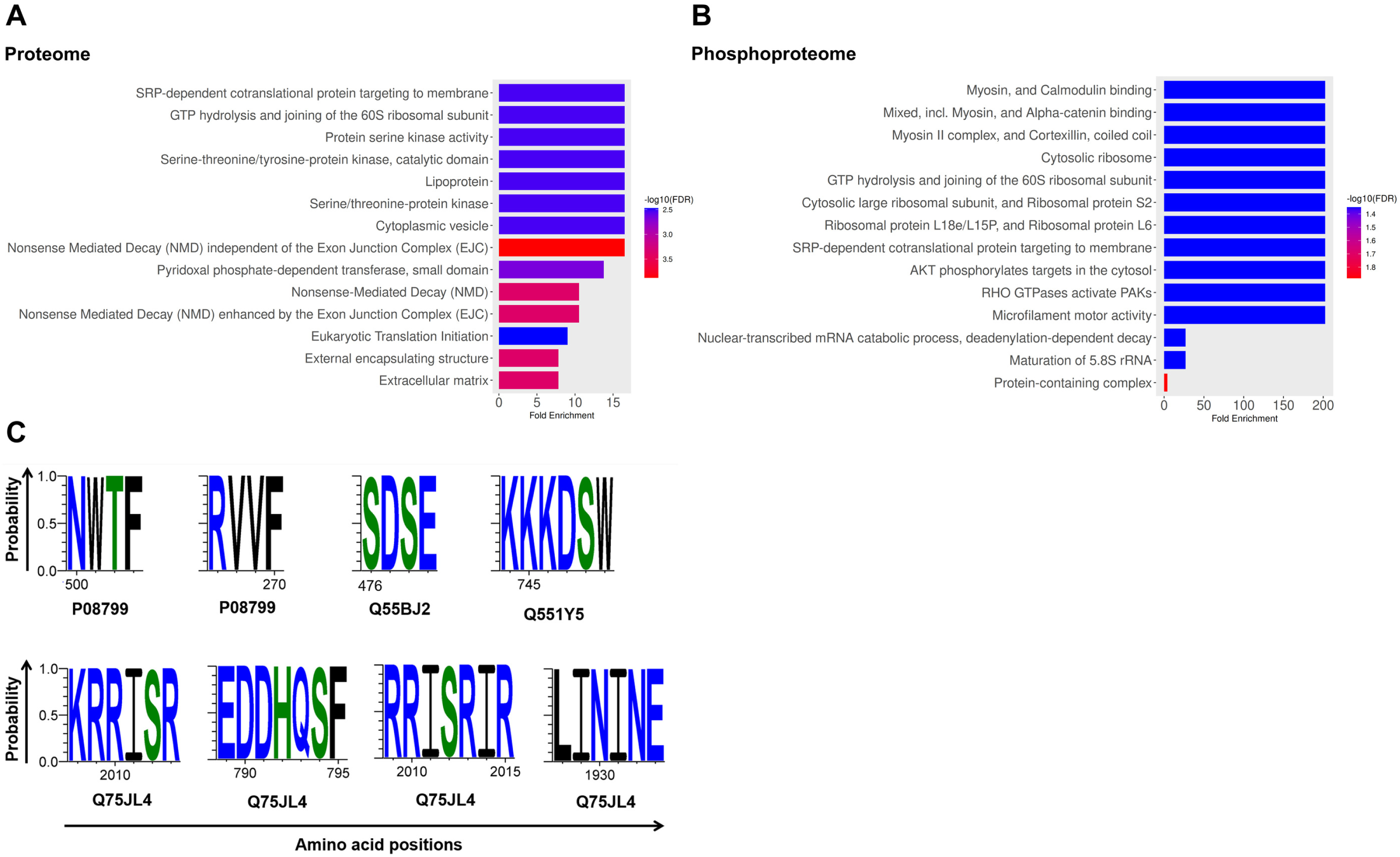
Functional enrichment and motif analyses of proteins and phosphoproteins regulated by polyphosphate at 24 hours. (A, B) Top enriched Gene Ontology (GO) and pathway terms for significantly regulated (A) proteins and (B) phosphoproteins following 15 µg/mL polyP treatment. Bar length indicates fold enrichment, and bar color represents statistical significance as −log_10_(FDR) from blue (lowest) to red (highest) at an FDR cutoff of 0.05 (pathway size = 2-5000). (C) Sequence logos of candidate kinase phosphorylation and phosphatase recognition motifs in selected polyP-regulated phosphoproteins, labeled by UniProt accession number (x-axis: amino acid position; y-axis: residue probability).

Supplementary File S4, Tab 3). Enriched terms also include serine/threonine/tyrosine-protein kinase catalytic activity and protein kinase domains, as well as nonsense-mediated mRNA decay and exon-junction-complex-associated mRNA surveillance. Other enriched categories included cytoplasmic vesicles, extracellular matrix, and extracellular structures (**Figure 2A**).

Analysis of the phosphoproteomic dataset identified enrichment of terms associated with translation and protein targeting, including GTP hydrolysis and joining of the 60S ribosomal subunit and signal recognition particle-dependent cotranslational targeting to the membrane (**Figure 2B; Supplementary File S5**). Additional enriched terms included myosin and calmodulin binding, myosin-containing complexes, cytoskeletal motor activity, AKT-mediated phosphorylation, and Rho GTPase-dependent activation of p21-activated kinases (PAKs). Terms associated with rRNA maturation and deadenylation-dependent mRNA decay were also enriched **(Figure 2B; Supplementary File S5)**. Significant proteins associated with these enriched terms in the proteome and phosphoproteome datasets are listed in Supplementary File S6.

Because several proteins with altered phosphorylation participate in cytoskeletal regulation or RNA metabolism, we searched their full-length UniProt sequences for candidate kinase-substrate and phosphatase-recognition motifs using FIMO and SCANSITE 4 (34, 35) to retain motifs that tryptic digestion could split at lysine or arginine (36), and to identify candidate residues when a phosphopeptide contains more than one serine, threonine, or tyrosine (37). Myosin II heavy chain (P08799), with increased phosphopeptide abundance, contained candidate motifs matching the consensus sequences for Polo-like kinase recognition, D/E/N-x-S/T-*φ*, and protein phosphatase 1 recognition, R-V-x-F (**Figure 2C; Supplementary File S7**) (38). The CCR4–NOT complex component Not1 (Q75JL4), with increased phosphopeptide abundance, contained candidate motifs matching consensus sequences for cyclic GMP-dependent protein kinase, casein kinase 1, phosphorylase kinase, and protein phosphatase 2A-B56 recognition (**Figure 2C; Supplementary File S7**) (38). The CCR4–NOT complex initiates mRNA decay by shortening the poly(A) tail (39–42). The RRP45 protein (Q55BJ2), a component of the RNA exosome that degrades unstable mRNAs containing AU-rich elements within their 3’ untranslated regions (43–45), had decreased phosphopeptide abundance and contained a candidate casein kinase 2 motif, S/T-D/E-x-D/E. The Pumilio homology domain (PUM-HD) containing protein (Q551Y5), which brings the CCR4-NOT complex to specific target mRNAs (46), had decreased phosphopeptide abundance and contained a candidate cyclic GMP-dependent protein kinase motif, R/K-R/K-R/K-x-S/T-x (**Figure 2C; Supplementary File S7**) (38). These sequence matches identify candidate regulatory motifs across each full-length protein, but they do not map exclusively to the detected phosphopeptides or establish which enzymes phosphorylate or dephosphorylate these proteins.

### PolyP treatment reduces cortical enrichment of myosin II

Phosphorylation of Thr1823, Thr1833, and Thr2029 in the C-terminal tail of the *Dictyostelium* myosin II heavy chain inhibits filament assembly and promotes redistribution of myosin II from the cell cortex to the cytoplasm (47, 48). In our phosphoproteomic analysis, myosin II heavy chain (P08799) showed increased phosphoprotein abundance following polyP treatment, although it was not quantified in the total proteome dataset. The myosin II phosphopeptide altered after 24 hours spanned amino acid positions 171–185 within the motor domain (**Figure 2C; Supplementary File S7**), outside the established C-terminal tail sites (47, 48). Motif scanning of the full-length protein identified a candidate Polo-like kinase recognition motif, at residues 500-503 (**Figure 2C; Supplementary File S7**). Because neither the detected phosphopeptide nor this candidate motif overlaps the established C-terminal regulatory sites, their relationship to myosin II localization remains uncertain. To determine whether polyP affects myosin II localization, cells were incubated with or without 15 µg/mL polyP for 24 hours and stained with a monoclonal antibody against the myosin II heavy chain (49, 50). Blebbistatin treatment was included as a control for altered myosin II organization (51). The cell-permeable small molecule blebbistatin binds to the myosin-ADP-Pi complex and inhibits the rate at which inorganic phosphate (Pi) is released, trapping the myosin in an F-actin weak-binding state (51, 52). In untreated cells, myosin II staining was concentrated at the cell cortex. In polyP-treated cells, cortical staining was reduced and the cytoplasmic signal appeared more prominent. Blebbistatin-treated cells showed a qualitatively similar reduction in cortical myosin II staining (**Figure 3A**). Corrected total cell fluorescence, calculated after removing the background of secondary antibody alone staining, was used to compare overall myosin II immunofluorescence staining among the three conditions (53).

**Figure 3.**
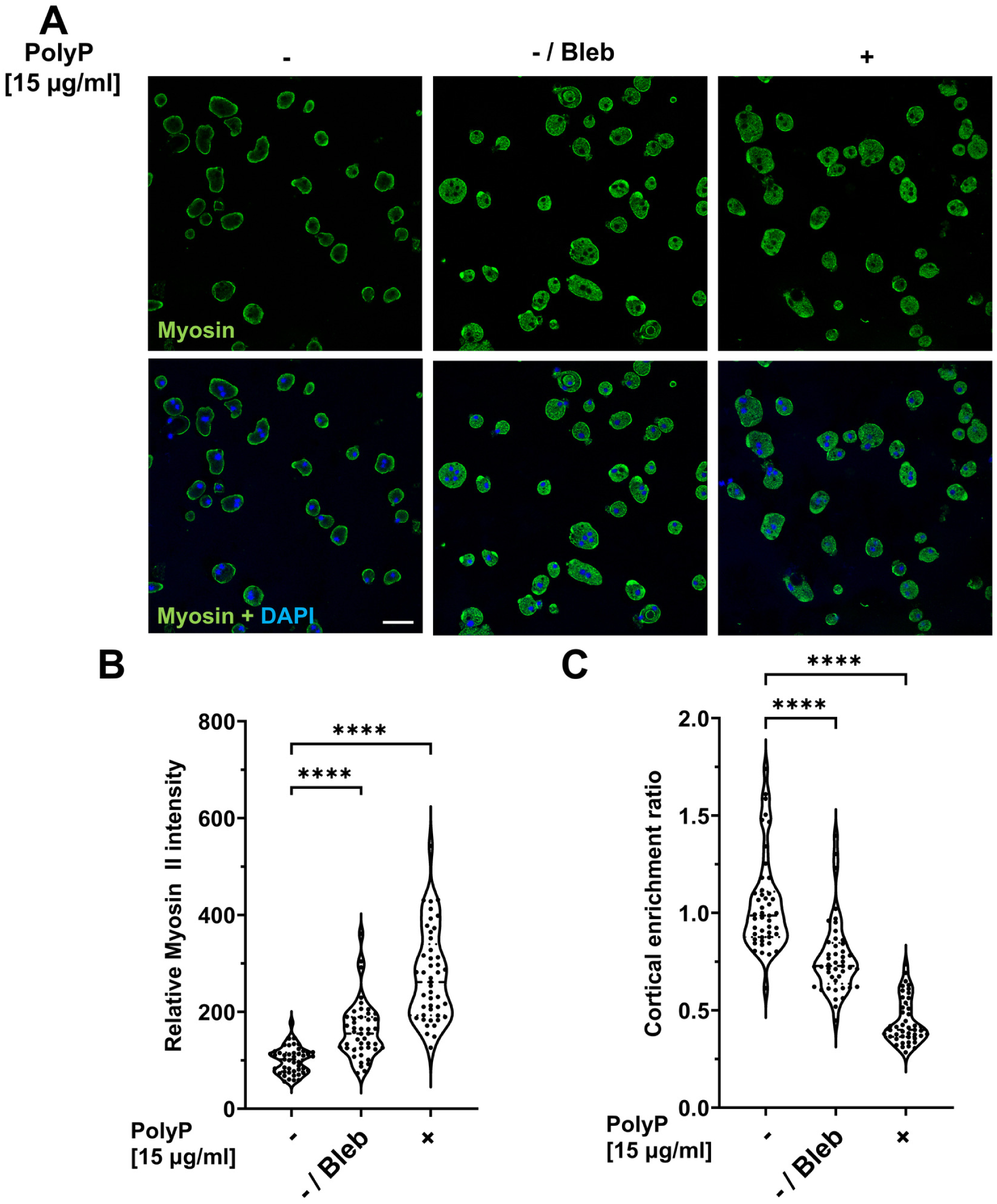
Polyphosphate treatment reduces cortical enrichment of myosin II after 24 hours. (A) Representative confocal immunofluorescence images of *D. discoideum* cells immunostained for myosin II (green) and counterstained with DAPI (blue) in the absence of polyphosphate (polyP) (–) and in the presence of blebbistatin (–/Bleb) or 15 µg/mL polyP (+). Bars are 20 µm. (B–C) Relative myosin II intensity was calculated using corrected total cell fluorescence (CTCF) per condition (B), and the cortical enrichment ratio was calculated as the ratio of peak cortical intensity relative to the mean cytoplasmic intensity per condition (C), as defined in (A) for 45 cells per condition in each of three independent experiments. \*\*\*\**p* < 0.0001 (Kruskal-Wallis test).

Cells treated with polyP or blebbistatin showed higher whole-cell myosin II fluorescence than untreated cells (**Figure 3B**). To quantify myosin II localization, we calculated the ratio of peak cortical fluorescence to mean cytoplasmic fluorescence. PolyP- and blebbistatin-treated cells had lower cortical-enrichment ratios than untreated cells (**Figure 3C**). To determine whether the altered myosin II localization was associated with loss of plasma membrane integrity, propidium iodide uptake was measured under the treatment conditions used. The proportion of propidium iodide-positive cells was similar across these conditions (54) (**Figure S2**), indicating that the altered myosin II localization was not accompanied by an apparent loss of plasma membrane integrity. Together, these results indicate that polyP reduces the cortical enrichment of myosin II and increases its relative distribution within the cytoplasm.

### PolyP treatment reduces lysosomal β-hexosaminidase activity

Our proteomic analysis showed that polyP decreased the abundance of V-type proton ATPase catalytic subunit A (**Supplementary File S1, Tab 5)** and increased its methionine oxidation (**Figure S1; Supplementary File S3, Tab 4**), although it was not detected in the phosphoproteome. V-ATPase is required for phagosome acidification (55), and an acidic environment is necessary for lysosomal enzyme activity (56). In addition, extracellular polyP facilitates bacterial survival in *D. discoideum* and reduces phagosome acidification and lysosomal activity (13). We therefore examined whether polyP treatment reduces lysosomal β-hexosaminidase activity. β-hexosaminidase activity was measured in whole-cell lysates from four biological replicates and normalized to total protein. Comparable protein levels among samples were verified by Coomassie staining (**Figure S3**). The V-ATPase inhibitor bafilomycin A1 was used as a positive control for reduced lysosomal activity (57). PolyP and bafilomycin A1 reduced β-hexosaminidase activity compared with untreated controls (**Figure 4A**). Neither polyP nor bafilomycin A1 treatment increased propidium iodide uptake under these conditions (**Figure S2**), indicating that the reduction in β-hexosaminidase activity was not associated with loss of cell viability. Together, these results indicate that polyP reduces some lysosome-associated hydrolytic activity.

**Figure 4.**
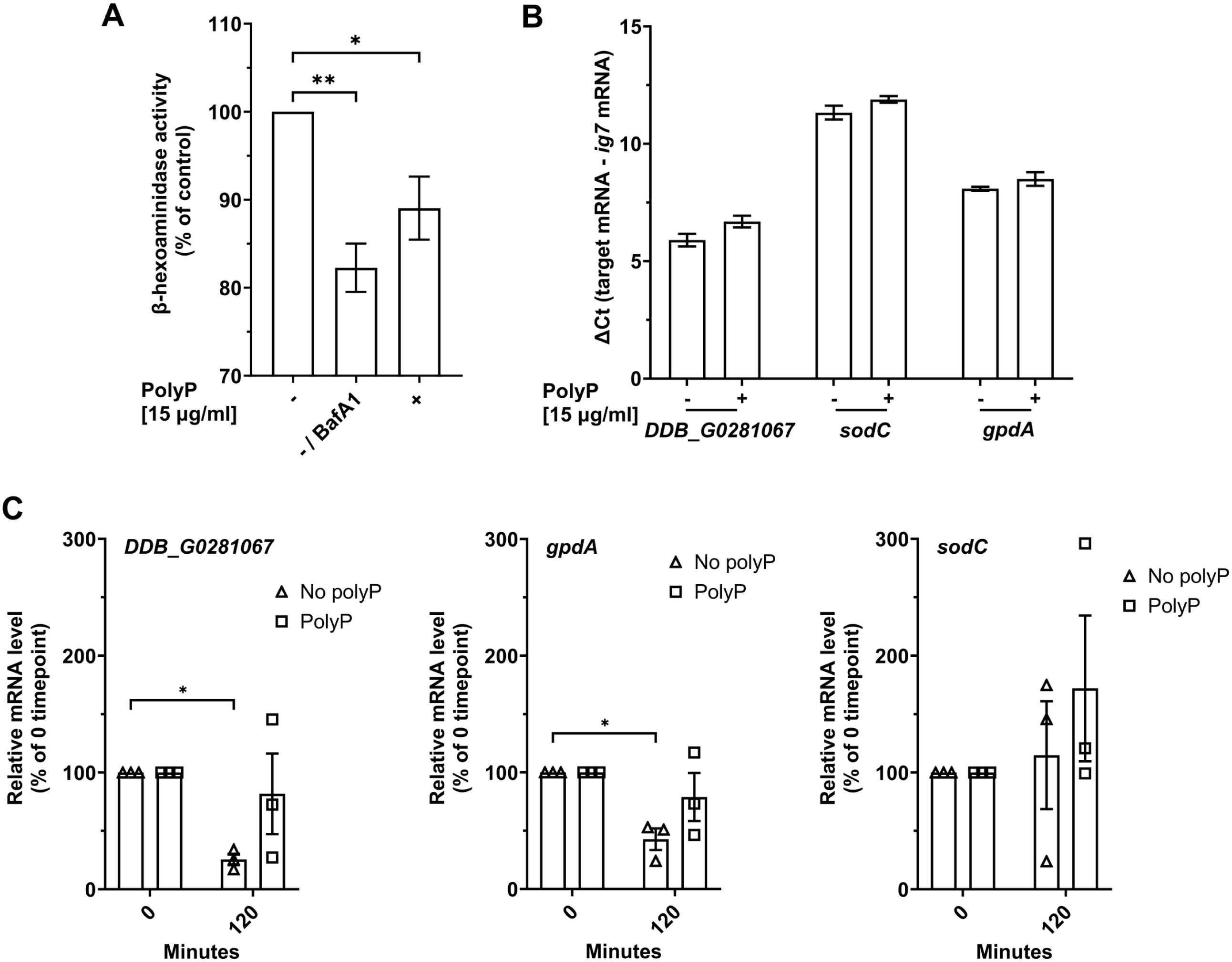
Polyphosphate treatment reduces lysosomal function and mRNA degradation. (A) β-hexosaminidase activity was measured in the absence of polyphosphate (polyP) (–) and in the presence of bafilomycin A1 (–/BafA1) or 15 µg/mL polyP (+). The value for the no polyP treatment was set to 100%. (B) Baseline ΔCt values (target mRNA relative to *ig7* rRNA) are shown for untreated (−) and polyP-treated (+) cells at the time of actinomycin D addition. (C) Relative mRNA remaining at 0 and 120 minutes post-actinomycin D treatment for *DDB_G0281067*, *gpdA* and *sodC*, calculated by the ΔΔCt method, was plotted as the percentage (%) of mRNA remaining relative to the 0-minute value for each treatment (set to 100%). All values are mean ± SEM of four (A) or three (B and C) independent experiments. \**p* < 0.05, \*\**p* < 0.01 (Tukey’s multiple comparisons test for A; Šídák’s multiple comparisons test for B and C).

#### PolyP treatment slows the degradation of *DDB_G0281067* and *gpdA* mRNAs

Phosphoproteomic analysis showed increased phosphopeptide abundance for the CCR4–NOT complex subunit Not1 and decreased phosphopeptide abundance for RRP45 and a protein containing a PUM-HD after polyP treatment (**Supplementary File S2, Tabs 4 & 5**). As noted earlier, all three proteins increase mRNA degradation (39–46). Not1 and the PUM-HD protein exhibited these changes in phosphopeptide abundance without any significant changes in their total protein abundance, indicating alterations in their phosphorylation states. In contrast, RRP45 showed a concurrent decrease in both total protein abundance and phosphopeptide abundance. These measurements do not distinguish a change in RRP45 phosphorylation from a change in the amount of RRP45 protein. Because phosphorylation of CCR4-NOT subunits can reduce the complex’s deadenylase activity (58), we investigated whether these polyP-induced changes to the mRNA decay machinery alter the stability of specific transcripts. We selected *DDB_G0281067*, which encodes a putative transmembrane protein of unknown function, and *sodC*, which encodes an extracellular Cu/Zn superoxide dismutase, because both are established targets of the tristetraprolin-family RNA-binding protein TtpA that promotes deadenylation and interacts with CCR4-NOT complex through a conserved C-terminal CNOT1 binding (CNB) domain. Levels of both transcripts increase following disruption of TtpA-mediated mRNA regulation (59).

To determine whether polyP affects the stability of these transcripts, we inhibited transcription with actinomycin D (60) and verified that the extracted total RNA was intact before real-time quantitative PCR (RT-qPCR) analysis **(Figure S4A)**. The levels of two putatively short-lived mRNAs (*DDB_G0281067*, *sodC*) and a control mRNA encoding glyceraldehyde-3-phosphate dehydrogenase (*gpdA)* were measured by RT-qPCR at 0 and 120 minutes after actinomycin D addition. *gpdA* expression is relatively stable (61), and the mitochondrial large-subunit rRNA encoded by *rnlA* (also known as *ig7*) is a commonly used reference RNA (62). At the time of actinomycin D addition, the levels of all three transcripts relative to *rnlA* were similar in untreated and polyP-treated cells (**Figure 4B**). To verify primer specificity, PCR products were examined by agarose-gel electrophoresis and melting-curve analysis. Each primer pair produced an amplicon of the expected size and a predominant melting peak (**Figure S4B,C**). Between 0 and 120 minutes, *DDB_G0281067* and *gpdA* mRNA levels decreased significantly in untreated cells. At 120 minutes, the mean amount of each transcript remaining was higher in polyP-treated cells. No significant change was indicated for *sodC* (**Figure 4C**). Propidium iodide uptake was similar with and without actinomycin D at 120 minutes (**Figure S2**). Together, these results indicate that polyP may inhibit mRNA degradation.

## Discussion

High concentrations of extracellular polyP accumulate at high cell density to inhibit *D. discoideum* proliferation (17, 63) and cause chemorepulsion (18, 19), whereas lower concentrations cause some cells to retain viable ingested bacteria without inhibiting proliferation or nutrient uptake (31). However, how prolonged exposure to lower polyP concentrations alters the cells to favor bacterial survival remains unclear. Our findings show that prolonged exposure to a lower polyP concentration alters levels of proteins and phosphopeptides associated with translation, kinase signaling, cytoskeletal organization, and mRNA turnover, and reduces cortical myosin II enrichment and lysosomal enzyme activity. These findings suggest that the response to extracellular polyP extends beyond the phagosome and may reduce the turnover of cellular and ingested material as cells approach nutrient limitation.

Compared to our 24-hour treatment at 15 µg/mL, short exposure to a higher, chemorepellent concentration of polyP alters proteins involved in RNA metabolism, membrane trafficking, small-GTPase signaling, proteasome assembly, and the actin cytoskeleton (19). The overlap in cytoskeletal, signaling, and RNA-related pathways suggests that low and high polyP concentrations act on some of the same cellular machinery despite producing different cellular responses. Differences in the remaining affected pathways likely reflect both the lower concentration and the longer exposure time used here.

Enrichment of ribosome- and RNA-associated pathways in both the proteome and phosphoproteome suggests that prolonged polyP exposure may affect translation and RNA metabolism through changes in both protein abundance and phosphorylation. However, because phosphoprotein intensities were normalized to total sample abundance rather than individual protein levels, changes in phosphopeptide abundance may reflect altered phosphorylation, altered protein abundance, or both. Similarly, although motif analysis points to candidate upstream kinases and phosphatases, these sequence matches do not show which enzymes act on the detected sites, and a single 24-hour time point cannot distinguish early signaling events from later, sustained changes.

Because phosphorylation of three threonine residues in the myosin II C-terminal tail promotes filament disassembly and redistribution from the cortex to the cytoplasm (47, 48), the loss of cortical myosin II enrichment after polyP exposure is consistent with filament disassembly. The altered motor-domain phosphopeptide lies outside these tail sites, suggesting either an earlier wave of tail phosphorylation or a distinct motor-domain mechanism that keeps myosin II in the cytoplasm.

The V-ATPase consists of a peripheral V1 domain, which contains catalytic subunit A and carries out ATP hydrolysis, and a membrane-integrated V0 domain responsible for proton transport (55, 64). Lower levels of catalytic subunit A may impair V-ATPase function and contribute to polyP-mediated inhibition of phagosome acidification and lysosome activity (13), as well as reduced β-hexosaminidase activity. However, proton transport and organelle pH were not measured directly, so whether loss of subunit A accounts for the reduced enzyme activity remains unresolved.

Because methionine oxidation can alter protein stability or activity (65), higher oxidation of V-ATPase catalytic subunit A and serine hydroxymethyltransferase may destabilize these proteins and lower their abundance. Reduced methionine oxidation on myosin II heavy chain could likewise accompany its altered phosphorylation and cytoplasmic redistribution during prolonged polyP exposure. Methods that measure endogenous methionine oxidation while controlling for oxidation introduced during sample preparation and LC–MS/MS analysis (66) will help define which modifications occur in cells and whether they directly affect V-ATPase subunit A levels or myosin II localization.

PolyP metabolism contributes to bacterial RNA degradation and mitochondrial proteostasis (67, 68), and regulating mRNA stability may allow *D. discoideum* to maintain gene expression during prolonged polyP exposure without the energetic cost of new transcription. Because Pumilio-family proteins, the CCR4–NOT complex, and the RNA exosome act together to target transcripts, shorten poly(A) tails, and degrade mRNAs (41, 45, 46), polyP-associated changes across Not1, the PUM-HD protein, and RRP45 could slow decay at both the initiation and degradation steps. Preserving both a TtpA-regulated transcript (*DDB_G0281067*) and a metabolic transcript (*gpdA*) suggests that polyP slows general mRNA turnover, possibly to conserve existing templates for translation alongside the ribosome-associated changes seen in the proteome and phosphoproteome.

Together, these pathways support a model in which prolonged exposure to low polyP concentrations reduces overall cellular turnover (**Figure 5**). Targeted knockdowns or knockouts of these cytoskeletal, lysosomal, and mRNA-decay regulators will help determine which pathways are required for polyP to inhibit the killing of ingested bacteria (13).

**Figure 5.**
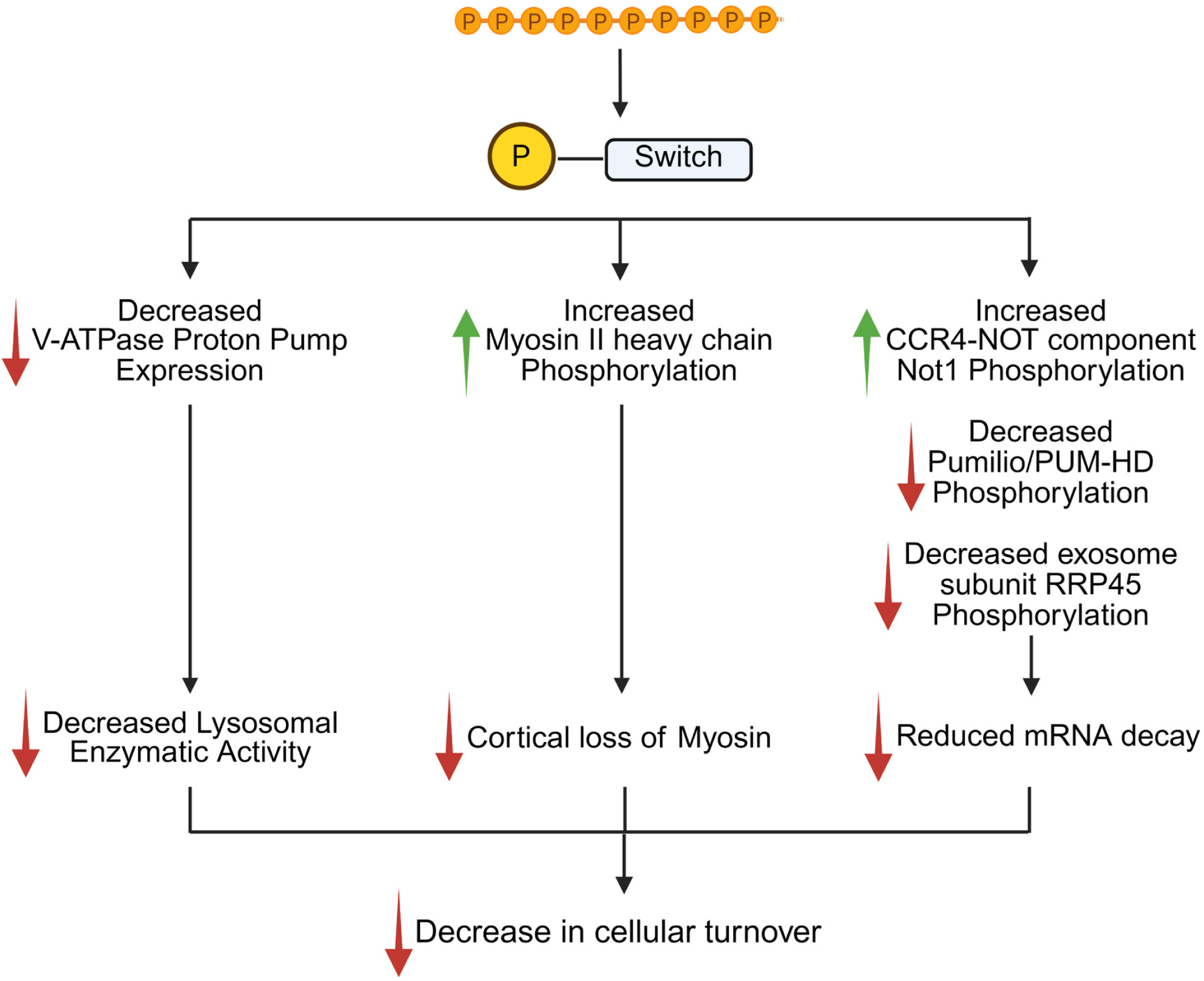
Proposed mechanism of polyphosphate-induced decrease in cellular turnover. Polyphosphate (polyP) treatment activates three major cellular responses that lead to lysosomal downregulation, cytoskeletal remodeling, and altered mRNA stability. Decreased expression of the V-ATPase proton pump may lead to a subsequent reduction in lysosomal enzymatic activity. The increase in myosin II heavy-chain phosphopeptide abundance accompanied reduced cortical enrichment of myosin II. Furthermore, changes in phosphopeptide abundance for Not1, the PUM-HD protein, and RRP45 suggest a possible link to transcript turnover. Together, these three pathways may decrease overall cellular turnover.

## Materials and Methods

### D. discoideum cell culture

Wild-type *D. discoideum* strain Ax2 (DBS0237699) cells were obtained from the *Dictyostelium* Stock Center (Northwestern University, Chicago, IL, USA) (69). *D. discoideum* cell cultures were maintained at 22 °C on lawns of DB *Escherichia coli* (DBS0350636, *Dictyostelium* Stock Center) on SM/5 agar plates (70). *D. discoideum* cell growth was maintained in 10 mL of HL5 medium (HLG0102, Formedium, Norfolk, England) or SIH defined minimal medium (SIH0102, Formedium, Norfolk, England) supplemented with 100 µg/mL dihydrostreptomycin (D-450-100, GoldBio, St. Louis, MO, USA) and 100 µg/mL ampicillin (A-301-100, GoldBio, St. Louis, MO, USA) to eliminate *E. coli* in *D. discoideum* cultures obtained from SM/5 agar. Routine culture maintenance was performed using HL5 medium, whereas all experimental assays were conducted using SIH medium. Cells cultured in HL5 were transferred to SIH medium for at least 24 hours prior to experiments. For HL5 and SIH growth media, cells were either in submerged culture on 100-mm tissue culture dishes (172931, Thermo Fisher Scientific, Waltham, MA, USA) or in suspension at 22 °C with continuous shaking at 180 rpm (MaxQ 4000, Thermo Fisher Scientific, Waltham, MA, USA) (71).

### Polyphosphate preparation

Sodium polyphosphate (average chain length ∼46; S0169, Spectrum, New Brunswick, NJ) was used for all assays (13, 17, 31). A polyphosphate stock solution was prepared in water to a concentration of 15 mg/mL, and the pH was verified to be ∼6.9. This stock solution was diluted 1000× in cell cultures to achieve a final concentration of 15 µg/mL polyP. An equivalent volume of water was added to control cultures.

### Proteome and phosphoproteome sample preparation and analysis

*D. discoideum* cells were grown in 10 mL of SIH medium at 22 °C with continuous shaking at 180 rpm until mid-log phase (3 × 10⁶ cells/mL). Cells were collected by centrifugation at 380 × g for 5 minutes at 22 °C and resuspended in 10 mL of fresh SIH medium to 1 × 10⁶ cells/mL. For polyP treatment, polyP was added to a final concentration of 15 µg/mL. After 24 hours, 3.5 mL aliquots of untreated and polyP-treated cell cultures were collected by centrifugation at 2000 × g for 5 minutes at 4 °C and placed on ice. The cell pellets were resuspended in 150 µL of ice-cold RIPA buffer (PI89901, Thermo Fisher Scientific, Waltham, MA, USA) supplemented with 1.5 µL of 10× protease and phosphatase inhibitor cocktail (11836170001, Roche Diagnostics, Basel, Switzerland). Lysates were incubated on ice for 60 minutes to ensure complete cell lysis. Following centrifugation at 18,000 × g for 10 minutes at 4 °C, 140 µL of the clarified supernatant was transferred to pre-chilled Eppendorf tubes. Aliquots of 10 µL were set aside for protein concentration determination, and the remaining supernatant was flash-frozen in liquid nitrogen and stored at −140 °C until three independent biological replicates were collected.

Proteomics and phosphoproteomics were performed at the University of Texas Southwestern (UTSW) Proteomics Core Facility (Dallas, TX, USA). Samples were shipped on dry ice to UTSW, where all sample processing, including protein quantification, reduction and alkylation, enzymatic digestion, phosphopeptide enrichment using titanium dioxide (TiO₂) beads, and peptide desalting, was carried out following standard protocols (19, 72). High-resolution LC-MS/MS analysis was performed using tandem mass tag (TMT)-based labeling on Orbitrap Fusion Lumos and Orbitrap Eclipse mass spectrometers (Thermo Fisher Scientific, Waltham, MA, USA).

Raw data were processed and analyzed using Proteome Discoverer 3.0 (73), applying a 1% false discovery rate (FDR) at the peptide and protein levels, and peptide identities were searched against the *Dictyostelium* UniProt protein database (74).

### Proteome and phosphoproteome data normalization and analysis

Protein and phosphoprotein abundances were normalized within each replicate by dividing each individual abundance value by the total proteome abundances for that replicate, thereby controlling differences in sample loading and instrument response. Because not all enriched phosphoproteins were detected in the total proteome dataset, phosphoprotein values were not normalized to individual protein abundances. Fold changes were calculated as the ratio of the normalized abundance of polyP-treated cells relative to the untreated control at 24 hours for each protein and phosphoprotein. Proteins, phosphoproteins, or methionine-oxidized peptides with missing values in one or more replicates, or proteins and phosphoproteins identified by only one representative peptide, were excluded from downstream analysis. Differential protein abundance and protein phosphorylation were assessed using paired two-tailed Student’s *t*-tests applied to normalized replicate values. Proteins meeting nominal *p* < 0.05 were selected for exploratory analysis. Benjamini–Hochberg correction was assessed separately for the 4,064 protein and 359 phosphoprotein tests. Volcano plots were generated using Prism 11.0.2 (GraphPad Software, San Diego, CA, USA).

When significant protein or phosphoprotein hits matched the closely related species *D. purpureum* instead of *D. discoideum* in the initial database search, we identified their corresponding *D. discoideum* orthologs via sequence similarity search tool BLAST (75) through the NCBI (76) or UniProt web interfaces (74). The resulting *D. discoideum* accession numbers were updated accordingly and are provided in the supplementary files. AlphaFold (77) and Foldseek (78) were used for structural homology-based searches to characterize uncharacterized hits detected in the proteome and phosphoproteome results.

### Functional annotation and motif analysis

Gene Ontology (GO) term functional enrichment analysis of significant changes in protein abundance and phosphorylation was performed using ShinyGO v0.85 (79) with the *D. discoideum* STRING v12.0 database (STRING.44689.*Dictyostelium*, ID#44689). Parameters were set to a false discovery rate (FDR) cutoff of 0.05, displaying 20 pathways, with a pathway size range of 2–5000 genes. KEGG pathways for a selected subset of *D. discoideum* genes were retrieved using DAVID (80, 81).

Full-length amino acid sequences of significant hits from the phosphoproteomics dataset were retrieved from UniProt. Kinase and phosphatase recognition motifs indexed in the literature (38, 82) were used as reference inputs for motif scanning with FIMO (34) and SCANSITE 4 (35).

Full-length sequences were scanned to preserve distal phosphatase docking motifs, recover basophilic kinase motifs that may be cleaved next to lysine or arginine during tryptic digestion, and predict which serine, threonine, or tyrosine residue may be phosphorylated when multiple candidate residues occur within a single phosphopeptide.

### Immunofluorescence

*D. discoideum* cells grown in SIH medium to mid-log phase (3 × 10⁶ cells/mL) were resuspended to 1 × 10⁶ cells/mL and treated with 15 µg/mL polyP or an equivalent volume of water (control) for 24 hours at 22 °C. Cells were collected by centrifugation at 380 × g for 5 minutes at 22 °C and resuspended in Sörensen’s buffer (17 mM Na_2_HPO_4_, 17 mM KH_2_PO_4_, pH 6.0) to 5 × 10⁵ cells/mL. A 2 mL volume of the cell suspension was seeded onto three poly-L-lysine (3438-200-01, R&D Systems, Minneapolis, MN, USA) –coated 15 mm diameter coverslips per well in 6-well plates (140685, Thermo Fisher Scientific, Waltham, MA, USA). As a positive control for cortical loss, cells were treated with 50 µM blebbistatin (20-339-11MG MilliporeSigma, Milwaukee, WI, USA) for 30 minutes. Cells were then flattened using the agar-overlay method as previously described (49, 50). The cells were fixed and permeabilized by flooding the well with ice-cold methanol/1% formalin and washed three times with PBS.

A single coverslip from each 6-well plate was used for immunostaining. Cells in a coverslip were blocked with 100 µL of 2% (w/v) bovine serum albumin (BSA) in phosphate-buffered saline (PBS) for 1 hour at room temperature. Myosin II was stained using a mouse monoclonal anti-*Dictyostelium* myosin II heavy chain primary antibody (AB_2721938, Developmental Studies Hybridoma Bank, Iowa City, IA, USA) diluted 1:200 in 2% BSA/PBS (100 µL per coverslip) and incubated overnight at 4 °C. Each coverslip was washed three times with 100 µL of PBS for 5 minutes each. Cells were then incubated with 100 µL of Alexa Fluor 488–conjugated donkey anti-mouse IgG (H+L) highly cross-adsorbed secondary antibody (A21206, Invitrogen, Eugene, OR, USA) diluted 1:500 in 2% BSA/PBS for 45 minutes at room temperature in the dark. Coverslips were washed three times with 100 µL of PBS for 5 minutes each and mounted onto glass slides using one drop of VECTASHIELD HardSet Antifade Mounting Medium with DAPI (H-1500-10, Vector Laboratories, Inc., Newark, CA, USA). For each coverslip, images from three randomly selected regions of interest (ROIs) were acquired with a 63× oil immersion objective on a Leica STELLARIS STED DMI-8 (Leica Microsystems, Wetzlar, Germany).

The freehand selection tool in ImageJ software (v1.54t) (83) was used to measure fluorescence intensities to determine the peak cortical value (within 1 µm of the edge) and the mean cytoplasmic value (within the center 40% of the cell). Measurements were taken for 45 cells per treatment condition per biological replicate. Corrected total cell fluorescence (CTCF) was calculated after accounting for background fluorescence using the formula: CTCF = Integrated Density − (Area of selected cell × Mean fluorescence of background readings) (84, 85). The cortical enrichment ratio was calculated as the ratio of peak cortical intensity relative to mean cytoplasmic intensity.

### Lysosomal activity assay

*D. discoideum* cells were grown and treated with 15 µg/mL polyP or an equivalent volume of water (control) as described in the immunofluorescent staining section. As a positive control for inhibition of lysosomal activity (57), a separate culture of wild-type cells was treated with 100 nM bafilomycin A1 (50-186-9239, MilliporeSigma, Milwaukee, WI, USA) for 4 hours prior to cell harvest. Following treatments, 1 × 10⁷ cells were collected by centrifugation at 380 × g for 5 minutes at 4 °C and washed with 1 mL of ice-cold PBS. Cells were lysed by adding 1 mL of lysis buffer (0.1% (v/v) NP-40 in 0.05 M MES, pH 6.5) (86). Clarified cell lysates were collected as supernatants following centrifugation at 10,000 × g for 10 minutes at 4 °C. Total protein concentration in clarified lysates was determined using a Pierce BCA Protein Assay Kit (23227, Thermo Fisher Scientific, Waltham, MA, USA) following the manufacturer’s instructions. To verify that equal volumes of lysate contained equivalent protein concentrations prior to the enzymatic assay, equal volumes of lysate (10 µL containing 5 µg protein) were resolved by SDS-PAGE and visualized with Coomassie Brilliant Blue staining. Lysosomal β-hexosaminidase activity was measured as previously described (87) with four independent biological replicates. Enzymatic activity was recorded as change in absorbance at 405 nm per minute per mg of protein and normalized to the untreated control, which was set to 100%.

### mRNA decay assay

*D. discoideum* cells were grown and treated with 15 µg/mL polyP or an equivalent volume of water (control) for 24 hours as described in the above assays. Actinomycin D (50-223-6876, AG Scientific, San Diego, CA, USA) was added to a final concentration of 5 µg/mL to halt transcription (60). Aliquots of 5 × 10⁶ cells were collected at 0 and 120 minutes post-actinomycin D addition and harvested by centrifugation at 380 × g for 5 minutes at 4 °C (88).

Total RNA was extracted using TRIzol reagent (15-596-026, Thermo Fisher Scientific, Waltham, MA, USA) following a modified protocol (89). Cell pellets were resuspended in 1 mL of TRIzol reagent and incubated for 5 minutes at room temperature. Chloroform (200 µL) was added, shaken vigorously for 15 seconds, incubated at room temperature for 3 minutes, and centrifuged at 12,000 × g for 15 minutes at 4 °C. The upper aqueous phase was transferred to a fresh tube, mixed with 500 µL of isopropanol by gentle inversion (10 times), and incubated at −20 °C for 1 hour. Following centrifugation at 12,000 × g for 10 minutes at 4 °C, the RNA pellet was washed with 1 mL of 75% (v/v) ethanol, centrifuged at 7500 × g for 5 minutes at 4 °C, air-dried for 5 minutes, and dissolved in 50 µL of RNase-free water (BP2484-100, Thermo Fisher Scientific, Waltham, MA, USA). RNA concentration and purity were measured using a NanoDrop One spectrophotometer (Thermo Fisher Scientific, Waltham, MA, USA), with all samples exhibiting A260/280 ratios between 1.82 and 1.96. The structural integrity of extracted RNA was verified by denaturing agarose gel electrophoresis (**Figure S4A).**

Contaminating genomic DNA was removed using dsDNase and complementary DNA (cDNA) was synthesized using a Maxima H Minus First Strand cDNA Synthesis Kit (FERK1682, Thermo Fisher Scientific, Waltham, MA, USA) with random hexamers according to the manufacturer’s instructions. Specificity of primers for *sodC*, *DDB_G0281067*, *gpdA*, and *ig7* (**Supplementary File S8**) was confirmed by PCR amplification and agarose gel electrophoresis prior to quantitative analysis. RT-qPCR was performed in a total volume of 16 µL per reaction containing 10 µL of 2× SYBR Green Master Mix (Applied Biosystems, 43-856-12, Carlsbad, CA, USA), 1 µL of forward primer (4 µM), 1 µL of reverse primer (4 µM), and 4 µL of cDNA template. Thermocycling conditions were: 50 °C for 2 minutes, 95 °C for 2 minutes, followed by 40 cycles of 95 °C for 15 seconds and 60 °C for 1 minute using CFX Opus 96 Real-Time PCR System (Bio-Rad Laboratories, Hercules, CA, USA).

Relative transcript abundance was calculated using the ΔΔCq method (90) with *ig7* as the internal reference gene (61, 62). Values at each time point were normalized to t = 0 minutes to determine the percentage of mRNA remaining. In parallel assays of plasma membrane integrity, cells were stained with 5 µg/mL propidium iodide and analyzed by flow cytometry. Unstained cells were included as a control (**Figure S2**).

## Statistical analysis

Statistical analyses were performed using Prism 11.0.2 (GraphPad, San Diego, CA) and the tests indicated in the figure legends. A *p* < 0.05 was considered to be significant.

## Data availability

Raw and processed proteomic and phosphoproteomic datasets have been deposited in the MassIVE repository at the University of California, San Diego Center for Computational Mass Spectrometry under accession number MSV000103618. All other raw data are available upon request to R.R.

## Acknowledgments

We thank the *Dictyostelium* stock center for providing the cells. S.K.S. performed experiments, analyzed data, and wrote the paper. A.T. and A.A.H.K. performed experiments and analyzed data. R.H.G. coordinated the study, revised the paper, and acquired funding. R.R. designed the study, performed experiments, analyzed data, wrote the paper, and acquired funding.

## AI Usage Policy

Generative AI technologies were used solely to improve the readability and language of the manuscript, and all AI-assisted writing was carefully reviewed and edited by the authors, who take full responsibility for the content of the publication.

